# Screening of NF-κB-directed inhibitors against Small Cell Lung Cancer Circulating Tumor Cell lines

**DOI:** 10.64898/2026.12.10.772818

**Authors:** Marie-Therese Eggerstorfer, Stickler Rath, Maximilian Hochmair, Lukas Weigl, Gerhard Hamilton

**Affiliations:** Institute of Pharmacology, Medical University of Vienna, 1090 Vienna, Austria; Karl Landsteiner Institute for Lung Research and Pulmonary Oncology, Klinik Floridsdorf, 1210 Vienna, Austria; Department of Special Anaesthesia and Pain Therapy, Medical University of Vienna, 1090 Vienna, Austria

**Keywords:** Small Cell Lung Cancer, Circulating Tumor Cells, NF-κB, Cytotoxicity

## Abstract

**Background:** Nuclear factor-κB (NF-κB) is a family of transcription factors that activate genes associated with proliferation, immune responses, inflammation and survival. In tumors, NF-κB activation causes increases in tumor cell proliferation, survival, metastasis, angiogenesis and chemoresistance. Small cell lung cancer (SCLC) is highly metastatic cancer and appears as an ultimately chemoresistant tumor that is associated with an extremely poor survival. NF-κB signaling plays an important role in promoting SCLC, thus targeting the IκB kinase/NF-κB pathway is a promising therapeutic avenue.

**Methods:** In this project, a large compound library including 33 NF-κB inhibitors was screened against two unique SCLC circulating tumor cell lines (CTC), namely BHGc10 and BHGc16, using MTT cell viability tests.

**Results:** A subset of fourteen NF-κB inhibitors appears to be most closely related to the NF-κB pathway, in contrast to the majority of compounds that target multiple cellular mechanisms. These inhibitors revealed IC_50_-values ranging from < 10 nM to 4 µM for both SCLC CTC cell lines (correlation coefficient r2 = 0.6). Compounds such as Bay-11-785, CLEFMA and Parthenolide exhibit marked antiproliferative activity at low concentrations against SCLC CTCs, corroborating the significance of NF-κB for this tumor entity. These three compounds synergize with cisplatin, the main cytotoxic drug in first-line treatment of SCLC. Conclusion: Several of these compounds with a favorable preclinical safety profile may be employed to treat SCLC patients and ameliorate their dismal prognosis. Efficient drug concentrations can be more easily achieved in peripheral circulation targeting CTCs for suppression of tumor dissemination. Furthermore, several of these compounds are reported here to increase the cytotoxicity of chemotherapeutics synergistically and may be employed in combination chemotherapy.

## 1. Introduction

Nuclear factor-κB (NF-κB) is a family of transcription factors that regulate the expression of genes involved in inflammation, immune responses, cell proliferation, differentiation, survival, and cellular stress responses [1]. NF-κB consists of homo- or heterodimers formed from the subunits RelA (p65), RelB, c-Rel, p50 (derived from NF-κB1/p105), and p52 (derived from NF-κB2/p100), with p50/RelA being the predominant dimer [2]. It resides in the cytoplasm in an inactive state, where it is bound to inhibitory IκB proteins (inhibitors of NF-κB), and can be activated by various stimuli, including cytokines such as tumor necrosis factor α (TNFα) and interleukin-1β (IL-1β), growth factors, and cellular stress, through either the canonical or non-canonical signaling pathways [3]. The canonical pathway is characterized by the degradation of inhibitory IκB by the IκB kinase (IKK) complex. Upon stimulation, receptor-proximal signaling complexes are formed that involve adaptor proteins such as tumor necrosis factor receptor–associated factors (TRAFs), which relay signals to the IκB kinase (IKK) complex. This complex consists of three subunits, IKKα and IKKβ, which act catalytically, as well as NF-κB essential modulator (NEMO), which has a regulatory function [4]. Phosphorylation of IκB leads to its ubiquitin-dependent proteasomal degradation, thereby allowing NF-κB dimers (predominantly p50/RelA) to translocate into the nucleus [5] (Figure 1). NF-κB subsequently induces the expression of proinflammatory cytokines, including TNFα and IL-1β, thereby establishing a positive feedback loop that amplifies inflammatory responses [6]. Furthermore, it also regulates the expression of growth factors and effector molecules downstream of multiple immune receptors, including the tumor necrosis factor receptor (TNFR), Toll-like receptors (TLRs), antigen receptors such as the T-cell receptor (TCR) and B-cell receptor (BCR), CD40, BAFFR, and others [5]. Continuous activation of NF-κB by autoimmune triggers, prolonged infections, and metabolic or oxidative stress leads to chronic inflammation, which is increasingly recognized as a key driver of tumor initiation and progression [7,8].

**Figure 1:**
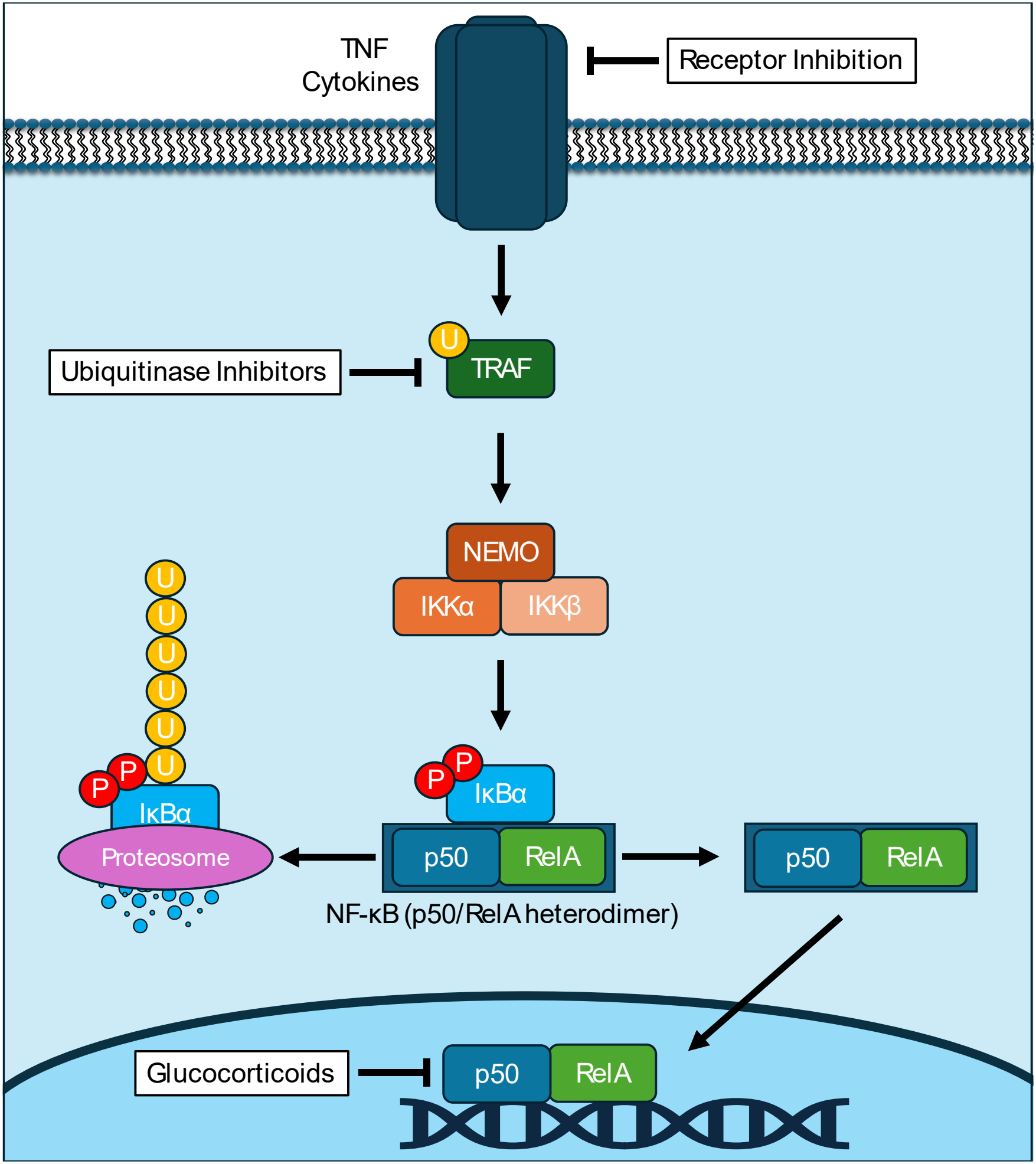
Canonical NF-κB signaling pathway. Simplified schematic of canonical NF-κB activation, showing receptor-mediated signaling through TRAF proteins, activation of the IKK complex, degradation of IκBα, and nuclear translocation of the p50/RelA NF-κB heterodimer.

Collectively, underlying infections and inflammation are linked to 15–20% of all cancer deaths [9]. In this context, NF-κB promotes oncogenic processes by sustaining a proinflammatory tumor microenvironment that supports malignant transformation, tumor cell survival, angiogenesis, and therapy resistance [7,10]. Moreover, NF-κB contributes to metabolic reprogramming in cancer cells by stimulating glycolysis and lipid biosynthesis and by limiting reliance on oxidative phosphorylation, thereby facilitating metabolic adaptability [7]. Consistent with the tumor-promoting functions of NF-κB, recent work has demonstrated that canonical IKK/NF-κB signaling is required for efficient development of small cell lung cancer (SCLC). Genetic disruption of this pathway in a mouse model, either by deletion of the regulatory IKK subunit NEMO or by loss of the NF-κB subunit RelA (p65), resulted in delayed tumor initiation, reduced tumor growth, and prolonged survival. Interestingly, enforced activation of IKK/NF-κB signaling in tumor cells did not further accelerate disease progression, indicating that physiological NF-κB activity is sufficient to support SCLC tumorigenesis [11]. Early and frequent nuclear localization of NF-κB p65 has also been reported in lung cancer and is significantly more pronounced in small cell lung cancer (SCLC) than in non-small cell lung cancer (NSCLC) [12]. These findings suggest a prominent role for NF-κB activation in SCLC pathogenesis and support NF-κB signaling as a promising therapeutic target. This study investigates the activity of NF-kB inhibitors in two proprietary SCLC circulating tumor cell (CTC) lines. Furthermore, selected NF-kB inhibitors were to be tested in combination with cisplatin for possible synergistic cytotoxic effects.

## 2. Materials and methods Cell lines

The CTC SCLC lines BHGc10 and BHGc16 were generated in our laboratory from peripheral blood samples. Both lines are classified within the SCLC-A transcription factor subtype. Collection and use of all patient-derived material were performed following written informed consent and in compliance with the protocol approved by the Ethics Committee of the Medical University of Vienna (approval no. 366/2003, Vienna, Austria).

### Cell culture

Cells were maintained in 75 cm² tissue culture flasks (658170, Greiner Bio-One GmbH, Kremsmünster, Austria) using RPMI-1640 medium (R8758, Sigma-Aldrich, St. Louis, MO, USA) supplemented with 10% fetal bovine serum (Eximus, Catus Biotech, Tutzing, Germany) and antibiotics (P4458, Sigma-Aldrich, Darmstadt, Germany). Cultures were incubated at 37 °C in a humidified atmosphere containing 5% CO₂ and were routinely passaged by medium exchange. Cells were generally collected by pipetting and cell numbers were determined using a LUNA automated cell counter (Biozym, Vienna, Austria).

### Compounds

All compounds were prepared as 10 mM stock solutions in dimethyl sulfoxide (DMSO). The compound set was sourced from the Transcription Factor (TF) Library L1380 (batch PHD156583), which consists of 704 small molecules (TargetMol, Wellesley Hills, MA, USA). Thirty-three compounds defined as NF-κB targeting by TargetMol were included in this study and used for initial testing (see Supplement Table S1). Following literature review and evaluation of specificity for NF-κB signaling, IC₅₀-values were subsequently determined for 14 selected compounds.

### Cytotoxicity assays

Half-maximal inhibitory concentration (IC₅₀) values were determined by seeding 1 × 10⁴ cells per well in 100 µL of complete RPMI-1640 medium supplemented with 10% fetal bovine serum and antibiotics into 96-well flat-bottom microtiter plates (92096, Techno Plastic Products AG, TPP, Trasadingen, Switzerland). Test compounds were applied as twofold serial dilutions in triplicate, and each experiment was conducted in at least three independent replicates. Following four days of incubation under standard cell culture conditions, cell viability was quantified by measuring absorbance at 450 nm using a modified MTT-based assay (EZ4U, Biomedica, Vienna, Austria).

### Statistical analysis

IC₅₀-values were derived from curves generated and analyzed with Origin 9.1 software (OriginLab, Northampton, MA, USA). A correlation line was fitted to assess the relationship in compound efficacy between the two cell lines. All compounds were tested in triplicate in both cell lines. Since variance equality could not be assumed across compounds and cell lines, Welch’s t-tests were performed for all compounds to evaluate significant differences in efficacy between the two cell lines. Drug interactions were evaluated using the Loewe Combination Index (CI) to determine whether combinations of two drugs exhibit synergistic (CI<1), additive (CI∼1) or antagonistic (CI>1) effects.

## 3. Results

After an initial testing of 33 compounds defined as NF-κB targeting by TargetMol, a comprehensive literature review of all compounds identified 14 compounds for further evaluation based on their reported specificity for the NF-κB pathway (Supplement Table S1, Table S2). Cytotoxic effects of the compounds investigated were determined in two distinct SCLC CTC lines. The compounds generally exhibited low IC_50_-values. TAK-243 was the most cytotoxic compound, since it revealed no IC_50_-values even at very low concentrations of down to 0.01 µM in both cell lines. Similarly, Triptolide, Bardoxolone Methyl, Withaferin A, Eriocalyxin B and Bigelovin showed high cytotoxic effects regardless of SCLC CTC cell line. BAY 11-7085, Nitidine chloride, CBL0137 hydrochloride, PK11007, Sulforaphene, CLEFMA, Parthenolide and its derivative Dimethylamino-Parthenolide (DMAPT) exhibited cytotoxicity within a low µM concentration range. The correlation coefficient for the two cell lines and drug sensitivity was r^2^ = 0.618 (without PK11007 and Parthenolide). A Welch-T-test revealed no significant differences between the two cell lines.

Representative illustration of the observed response patterns, dose-response curves of BAY 11-7085, CLEFMA, and Parthenolide are shown in Figures 2-4.

**Figure 2:**
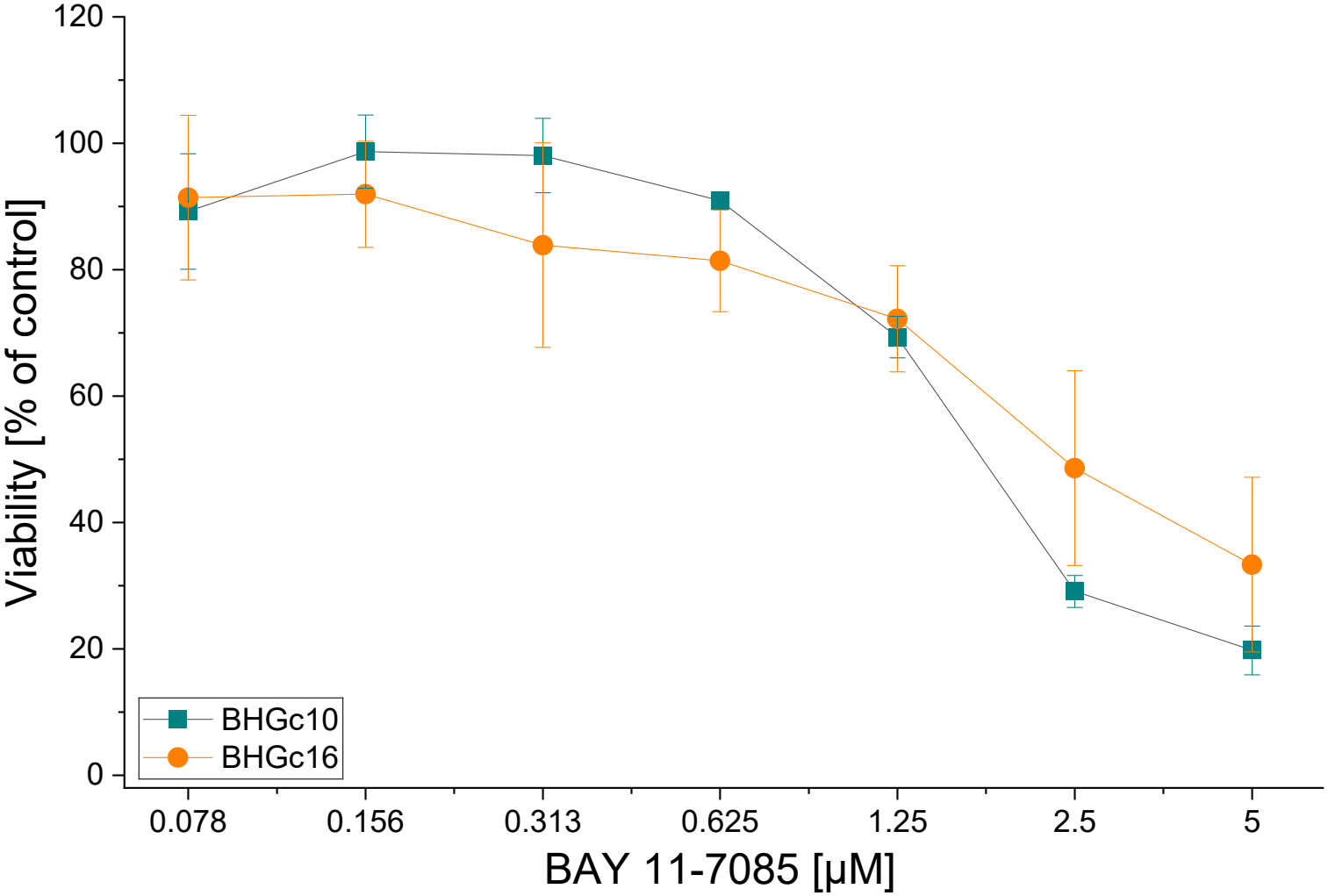
Dose-Response of Bay 11-7085 in SCLC Circulating Tumor Cell Lines. MTT cytotoxicity assay of the SCLC circulating tumor cell lines BHGc10 and BHGc16 treated with Bay 11-7085 (starting concentration 5 µM, two-fold serial dilutions). Data represents mean ± SD.

**Figure 3:**
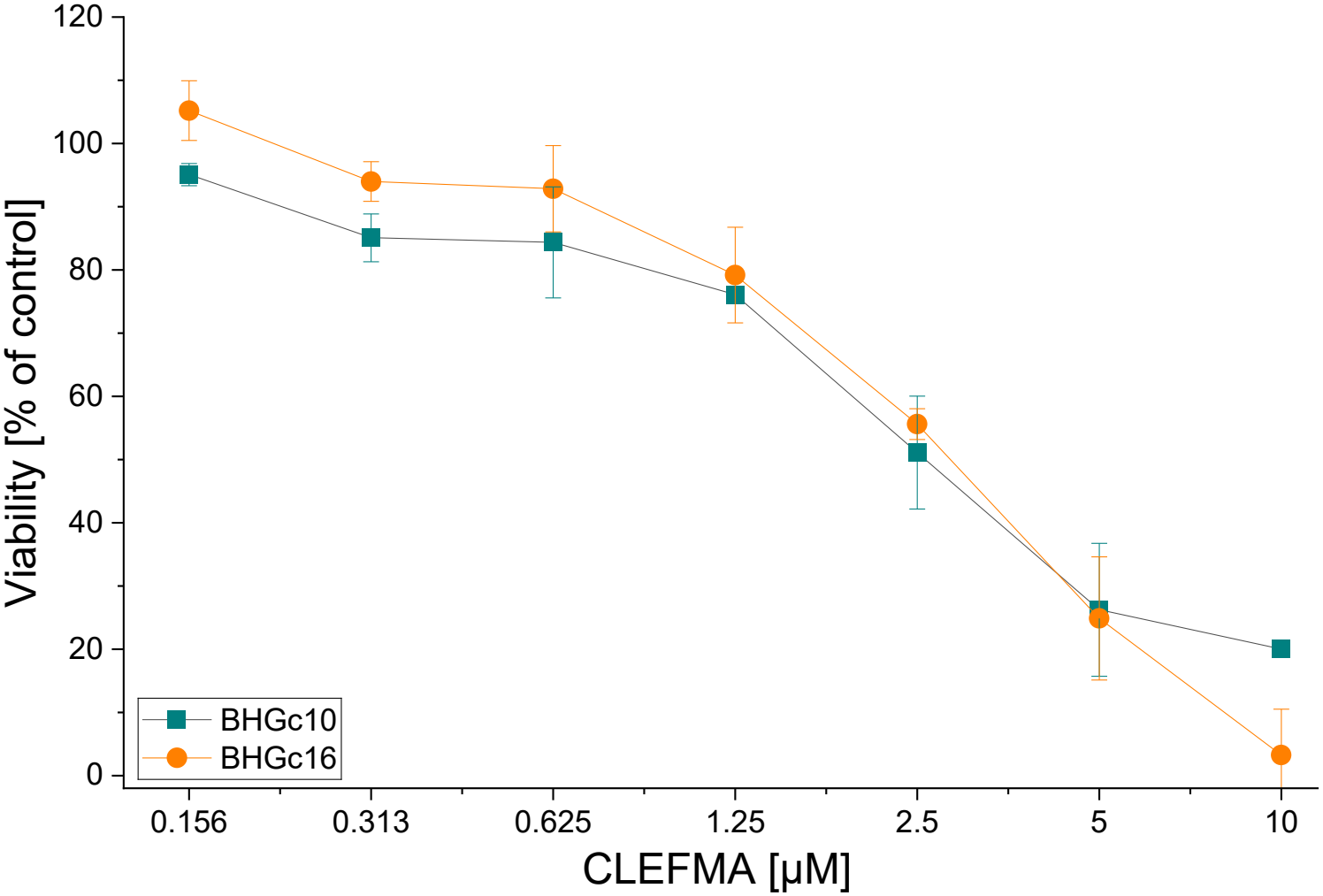
Dose-Response of CLEFMA in SCLC Circulating Tumor Cell Lines. MTT cytotoxicity assay of the SCLC circulating tumor cell lines BHGc10 and BHGc16 treated with CLEFMA (starting concentration 10 µM, two-fold serial dilutions). Data represents mean ± SD.

**Figure 4:**
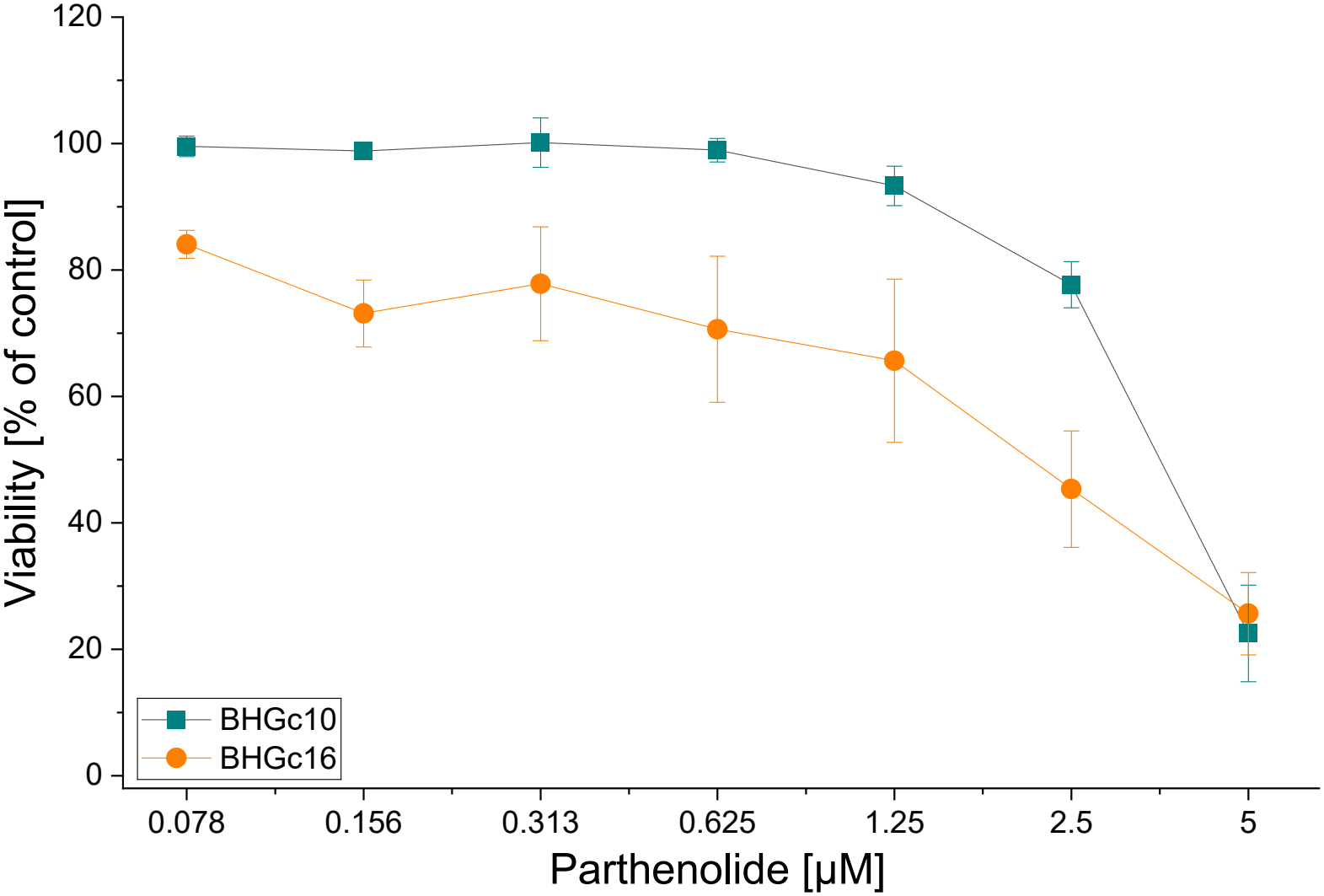
Dose-Response of Parthenolide in SCLC Circulating Tumor Cell Lines. MTT cytotoxicity assay of the SCLC circulating tumor cell lines BHGc10 and BHGc16 treated with Parthenolide (starting concentration 5 µM, two-fold serial dilutions). Data represents mean ± SD. Different drug combinations of cisplatin and Bay 11-7085, cisplatin and CLEFMA, as well as cisplatin and Parthenolide were conducted to discover possible synergistic drug interactions. The combination of cisplatin and Bay 11-7085 yielded synergistic effects for all values within the dilution range (10 µM – 0.02 µM) in BHGc10 (Fig. 5), while only the highest three concentrations showed synergistic effects in BHGc16 (10 µM – 2.5 µM) (Fig. 6). In contrast, a combination of cisplatin and CLEFMA only yielded synergistic values in BHGc10 for the highest two concentrations (Fig. 7), while all values within the dilution range showed synergistic effects in BHGc16 (Fig. 8). When cisplatin was combined with Parthenolide in BHGc10, synergy was only found at the highest (10 µM) and lowest (0.039 and 0.02 µM) concentrations (Fig. 9). In BHGc16 this combination yielded synergistic effects at 10 µM and 5 µM, as well as 0.156 µM - 0.02 µM (Fig. 10).

**Table 1:**
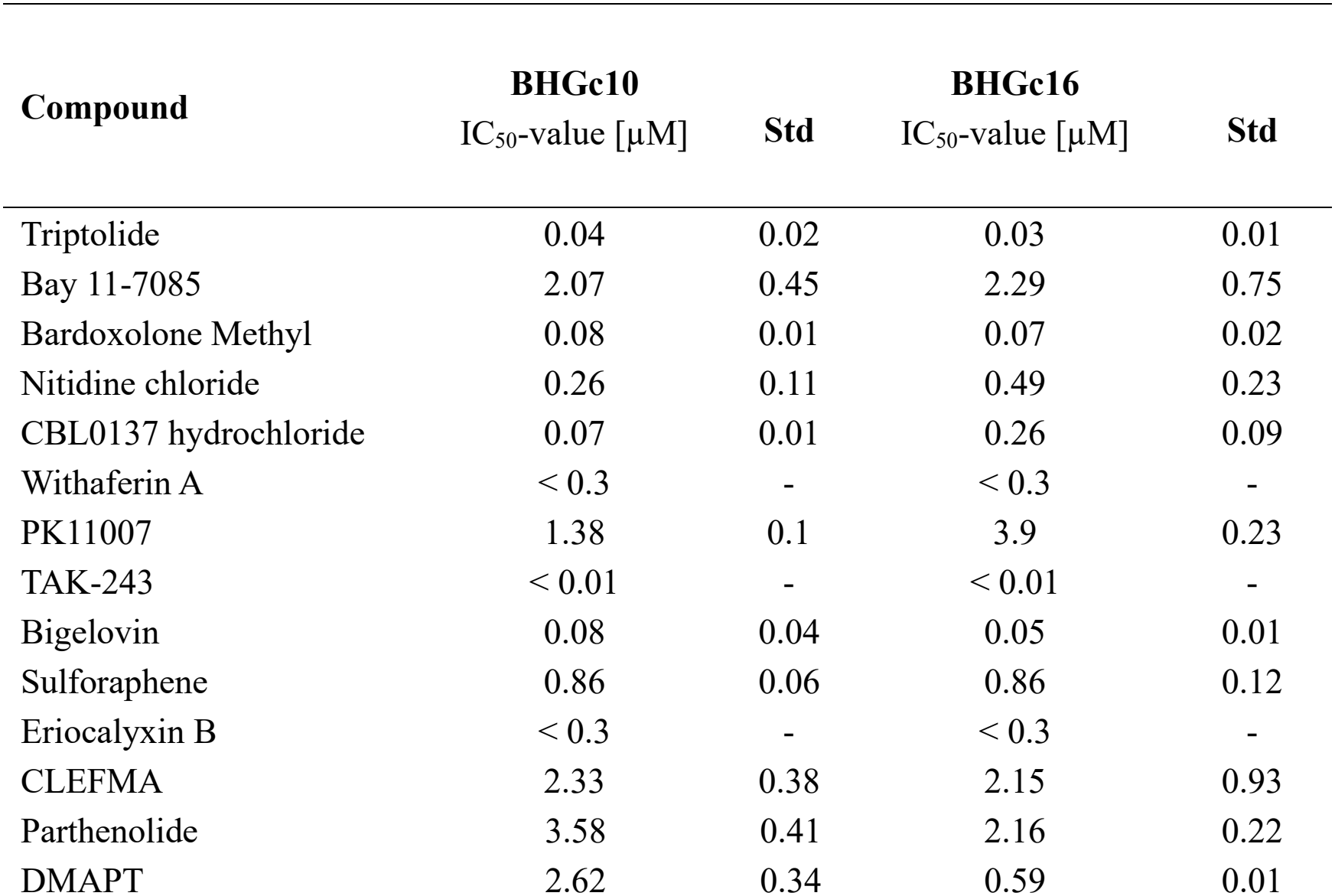
IC₅₀-values of NF-κB–Targeting compounds in BHGc10 and BHGc16 cells. The table summarizes the half-maximal inhibitory concentrations (IC₅₀-value, µM) of NF-κB–targeting compounds in BHGc10 and BHGc16 cells, reported as mean ± SD. There were no significant differences between the two cell lines.

| **Compound** | **BHGc10**<br>IC<sub>50</sub>-value [µM] | **Std** | **BHGc16**<br>IC<sub>50</sub>-value [µM] | **Std** |
|---|---|---|---|---|
| Triptolide | 0.04 | 0.02 | 0.03 | 0.01 |
| Bay 11-7085 | 2.07 | 0.45 | 2.29 | 0.75 |
| Bardoxolone Methyl | 0.08 | 0.01 | 0.07 | 0.02 |
| Nitidine chloride | 0.26 | 0.11 | 0.49 | 0.23 |
| CBL0137 hydrochloride | 0.07 | 0.01 | 0.26 | 0.09 |
| Withaferin A | < 0.3 | - | < 0.3 | - |
| PK11007 | 1.38 | 0.1 | 3.9 | 0.23 |
| TAK-243 | < 0.01 | - | < 0.01 | - |
| Bigelovin | 0.08 | 0.04 | 0.05 | 0.01 |
| Sulforaphene | 0.86 | 0.06 | 0.86 | 0.12 |
| Eriocalyxin B | < 0.3 | - | < 0.3 | - |
| CLEFMA | 2.33 | 0.38 | 2.15 | 0.93 |
| Parthenolide | 3.58 | 0.41 | 2.16 | 0.22 |
| DMAPT | 2.62 | 0.34 | 0.59 | 0.01 |

**Figure 5:**
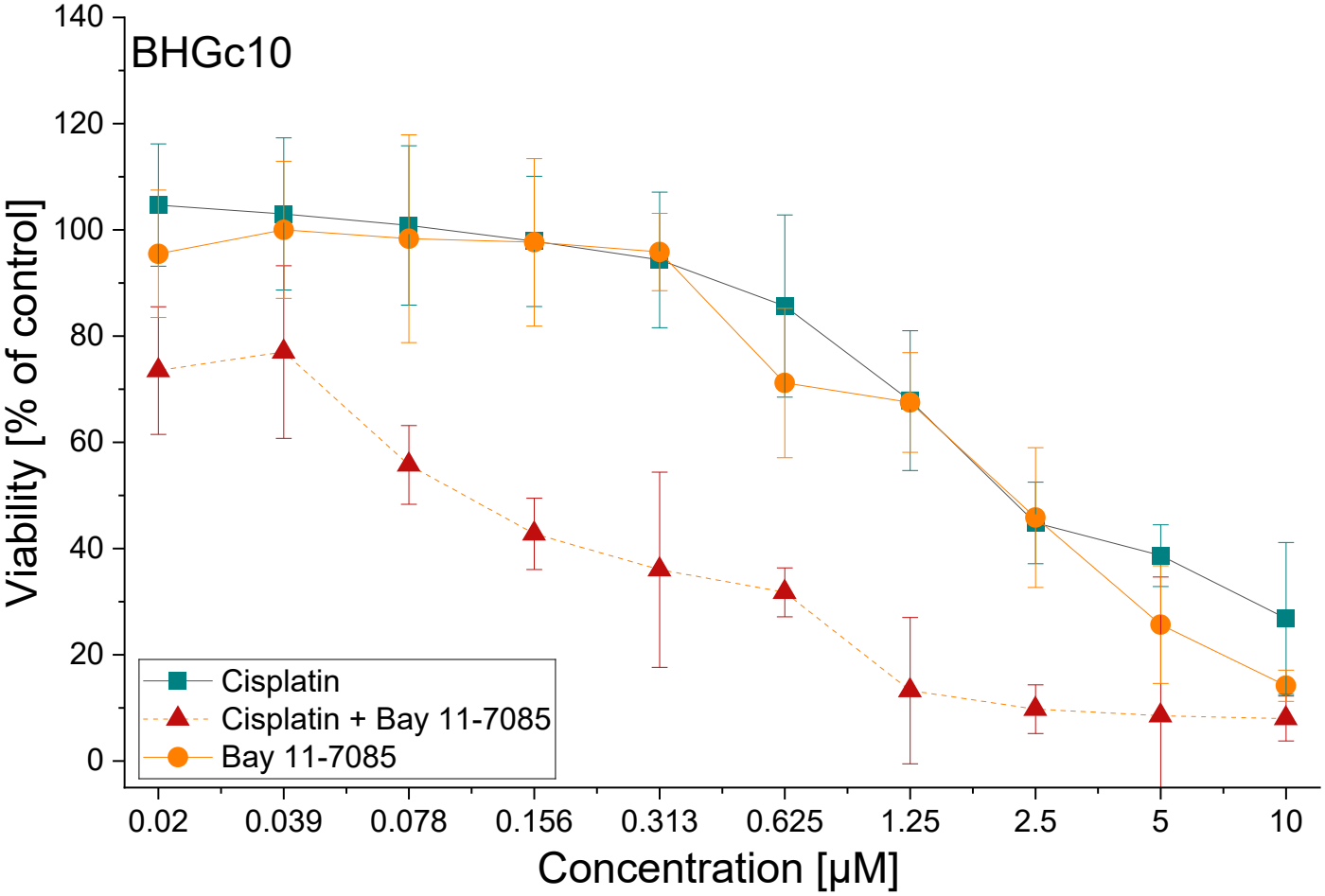
MTT cytotoxicity assay of the SCLC circulating tumor cell line BHGc10 treated with cisplatin and Bay 11-7085, as well as their combination (starting concentration 10 µM, two-fold serial dilutions). IC50-values were 2.18 µM for cisplatin, 2.24 µM for Bay 11-7085 and 0.11 µM for their combination. Loewe synergy (CI<1) was found for all concentrations of this dilution range. Data represent mean ± SD.

**Figure 6:**
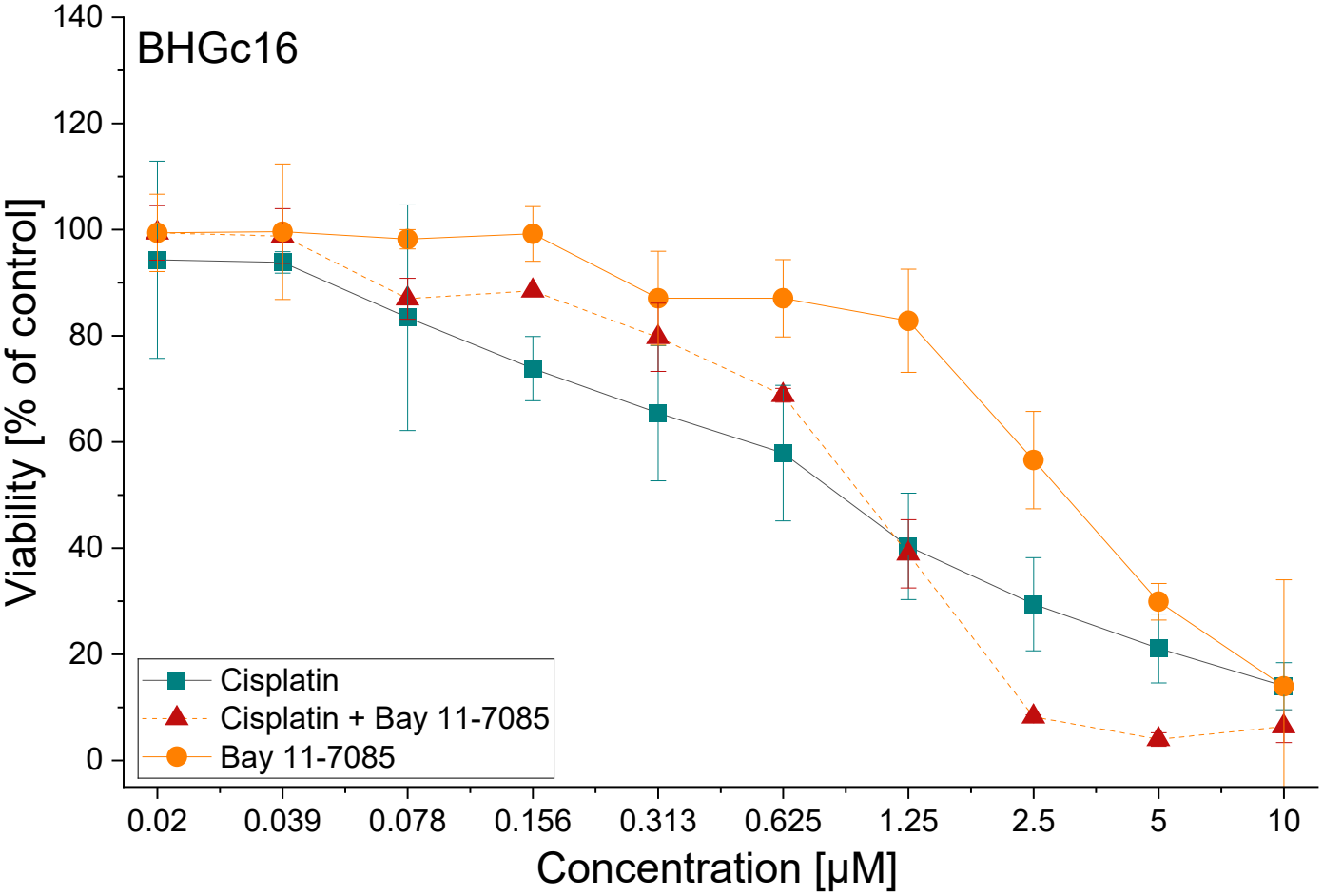
MTT cytotoxicity assay of the SCLC circulating tumor cell line BHGc16 treated with cisplatin and Bay 11-7085, as well as their combination (starting concentration 10 µM, two-fold serial dilutions). IC50-values were 0.9 µM for cisplatin, 3.1 µM for Bay 11-7085 and 1.02 µM for their combination. Loewe synergy (CI<1) was found for a range of 10 µM to 2.5 µM. Data represent mean ± SD

**Figure 7:**
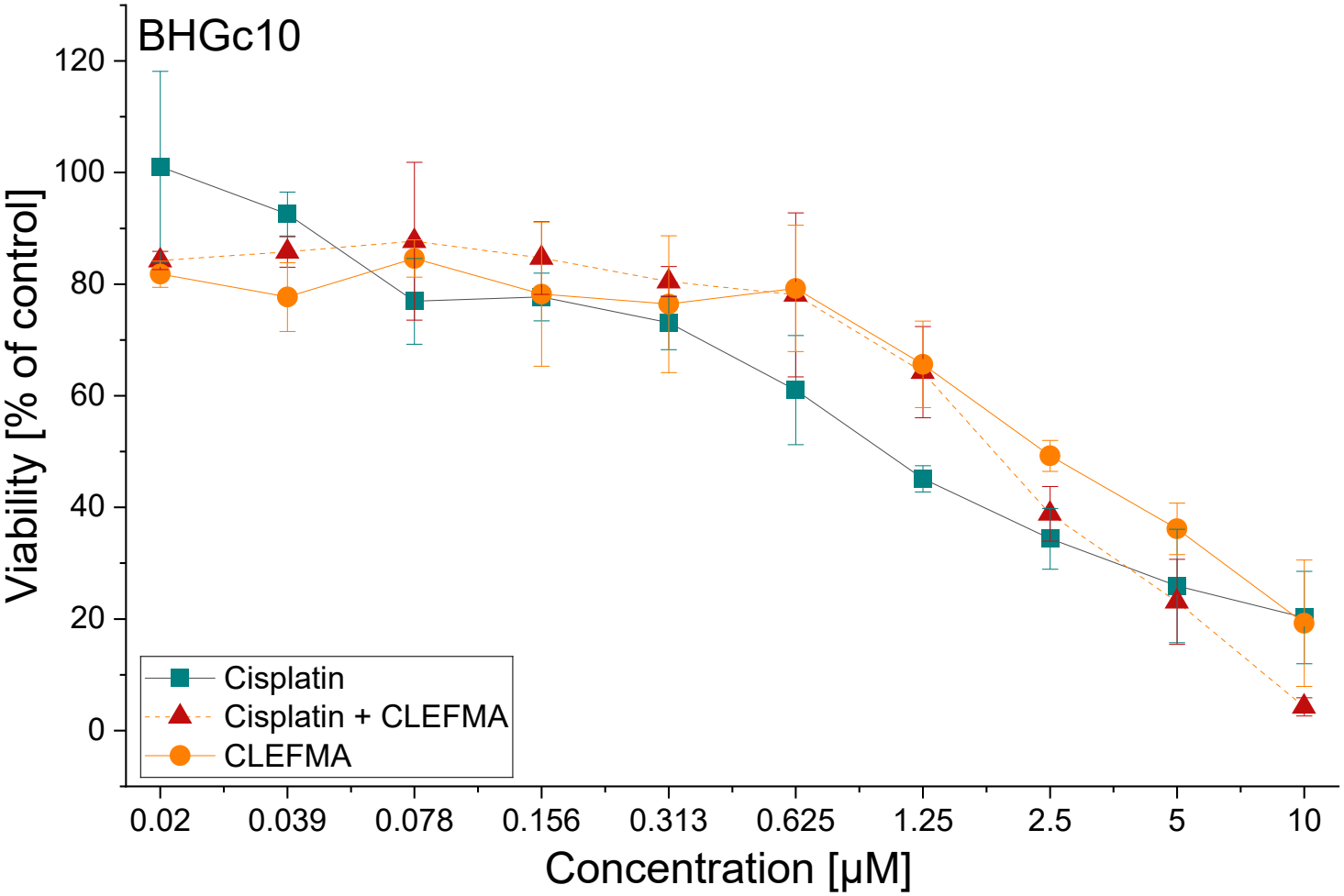
MTT cytotoxicity assay of the SCLC circulating tumor cell line BHGc10 treated with cisplatin and CLEFMA, as well as their combination (starting concentration 10 µM, two-fold serial dilutions). IC50-values were 1.05 µM for cisplatin, 2.5 µM for CLEFMA and 1.9 µM for their combination. Loewe synergy (CI<1) was found for 10 µM and 5 µM. Data represent mean ± SD.

**Figure 8:**
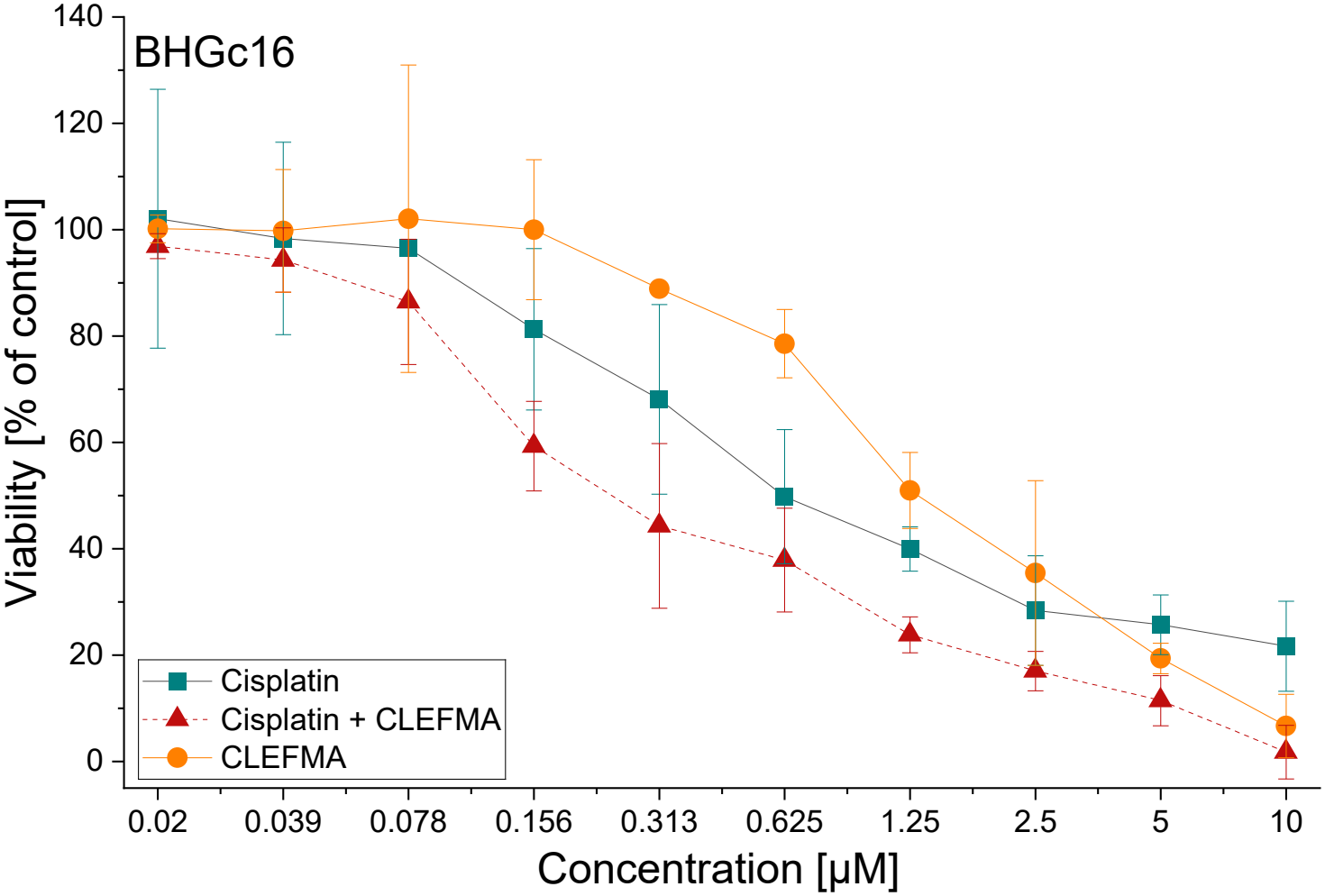
MTT cytotoxicity assay of the SCLC circulating tumor cell line BHGc16 treated with cisplatin and CLEFMA, as well as their combination (starting concentration 10 µM, two-fold serial dilutions). IC50-values were 0.63 µM for cisplatin, 1.32 µM for CLEFMA and 0.25 µM for their combination. Loewe synergy (CI<1) was found for all concentrations of this dilution range. Data represent mean ± SD.

**Figure 9:**
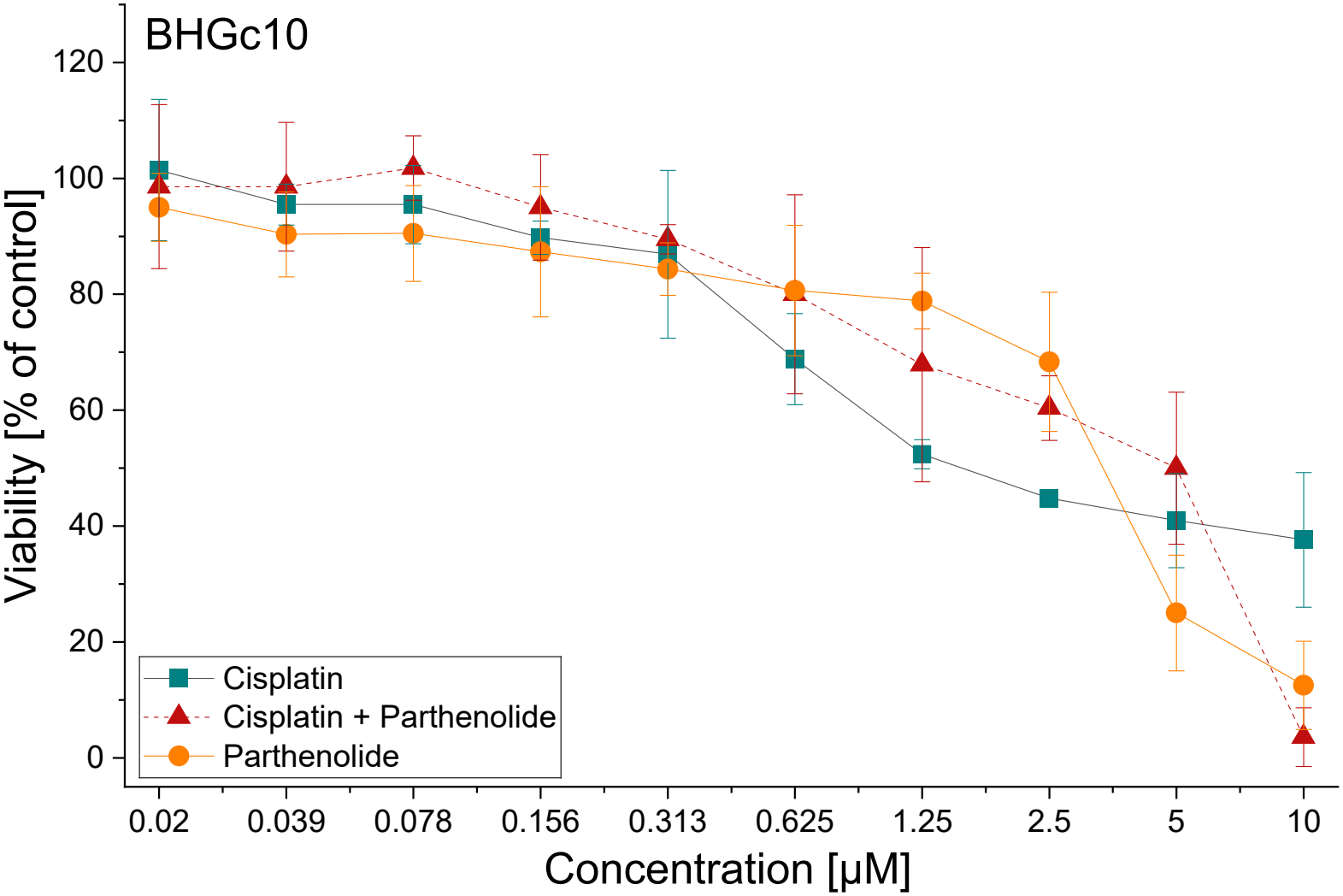
MTT cytotoxicity assay of the SCLC circulating tumor cell line BHGc10 treated with cisplatin and Parthenolide, as well as their combination (starting concentration 10 µM, two-fold serial dilutions). IC50-values were 1.68 µM for cisplatin, 3.5 µM for Parthenolide and 5.03 µM for their combination. Loewe synergy (CI<1) was found for the highest concentration as well as 0.039 µM and 0.02 µM. Data represents mean ± SD.

**Figure 10:**
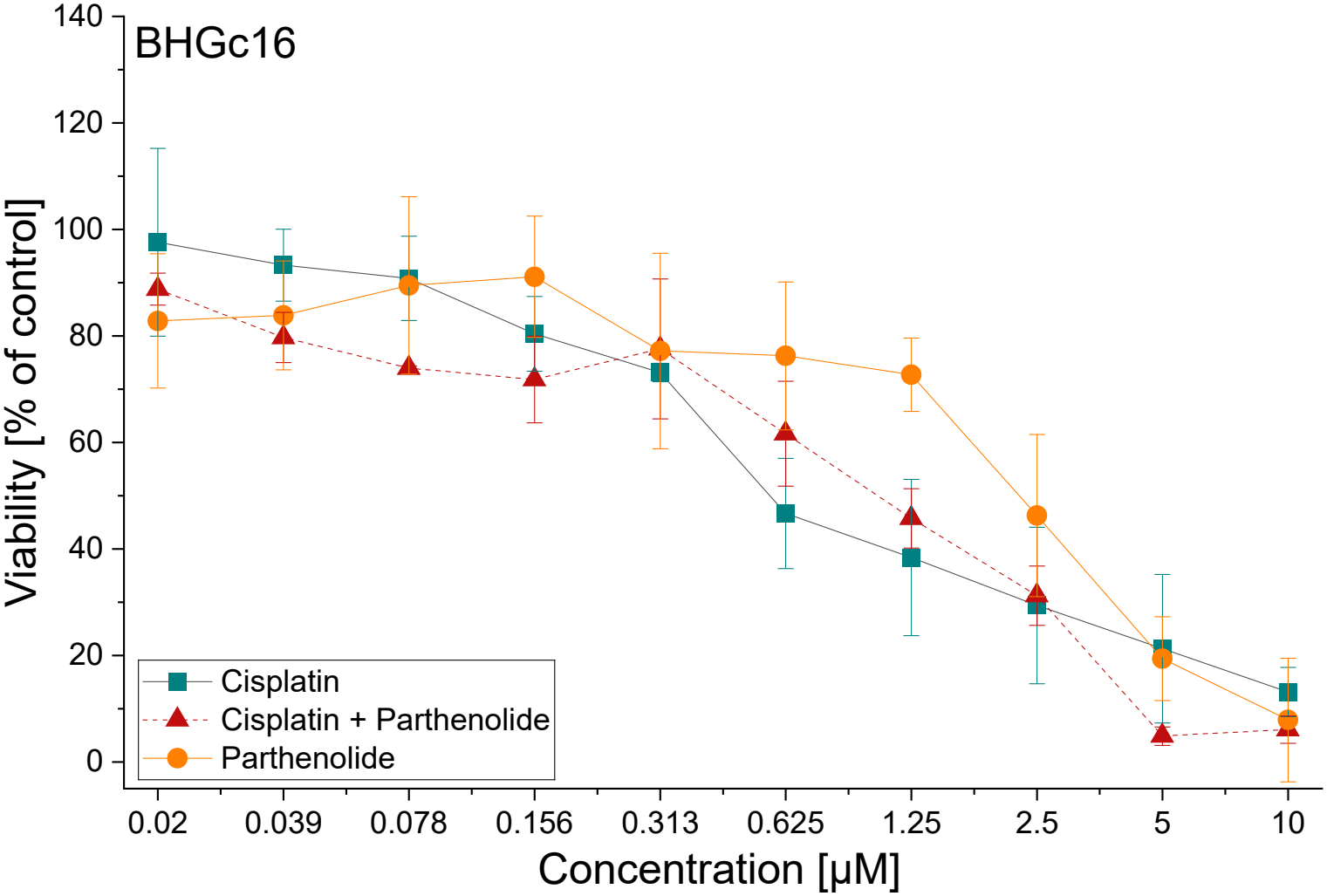
MTT cytotoxicity assay of the SCLC circulating tumor cell line BHGc16 treated with cisplatin and Parthenolide, as well as their combination (starting concentration 10 µM, two-fold serial dilutions). IC50-values were 0.58 µM for cisplatin, 2.34 µM for Parthenolide and 1.08 µM for their combination. Loewe synergy (CI<1) was found for the first two (10 µM and 5 µM) concentrations of this dilution range, as well as from 0.156 µM to 0.02 µM, all other concentrations (2.5 µM - 0.313 µM) showed an antagonistic effect. Data represent mean ± SD.

## 4. Discussion

Screening 704 compounds from a TF inhibitor library identified 33 drugs that, based on the supplier-provided target list, were associated with NF-κB. However, most compounds hit multiple targets besides NF-κB, including activator protein 1 (AP1), NRF2, VEGF, STAT3, chaperones, MAPK, COX-2, EGFR, HDACs, and others. Therefore, we selected TF inhibitors with closer association to NF-κB and high cytotoxic activity against both SCLC CTC cell lines. These preconditions were fulfilled by 14 inhibitors that are being further characterized.

Triptolide effects death of cancer cells by triggering apoptosis via heat shock protein HSP70, and cyclin dependent kinase (CDKs) by up-regulating expression of P21 [13]. Triptolide (10–30 nM) induces G2/M- and S-phase arrest in A375 human melanoma cells by downregulating NF-κB expression [14,15]. Furthermore, triptolide functions as an effective apoptotic inducer in a p53-independent manner and is therefore active against tumors with p53 mutation/deletion [16]. Through modulation of apoptotic proteins, triptolide produces ROS, decreases NF-κB, and sensitizes colorectal cancer cells to 5-FU [13]. Also, triptolide enhanced the cytotoxicity of carboplatin murine in ovarian xenografts [17]. A First-in-Human Phase I Study of minnelide, a water-soluble prodrug of triptolide in patients with advanced gastrointestinal cancers has been published [18]. Bay 11-7082 is a NF-κB inhibitor that suppresses TNFα-induced IκBα phosphorylation and inhibits the ubiquitin-specific proteases USP7 and USP21 [19]. Activation of NF-κB signaling is considered a driver of resistance to EGFR inhibitors in various cancers and, therefore, the combination of Gefitinib and Bay 11-7085 was able to decrease cell viability in a synergistic way. Inhibition of NF-κB by the inhibitor Bay 11-7085 repressed proliferation, survival, and invasion in osteosarcoma cells [20,21]. Bardoxolone Methyl (CDDO-Me) enhances cellular resilience to oxidative stress and inflammation by inducing Nrf2 and promoting the transcription of downstream antioxidant response element (ARE)-driven genes [22]. Bardoxolone methyl exhibits anticancer activity through several mechanisms, including directly blocking the NF-κB pathway by inhibiting IKK [23]. The drug was well tolerated in a first clinical trial for solid tumors and lymphomas [24].

Nitidine chloride (NC), a phytochemical alkaloid, was found to suppress cell proliferation, stimulate apoptosis, and induce cell cycle arrest, retard migration, invasion and metastasis. Moreover, NC is reported to sensitize cancer cells to chemotherapeutic drugs [25]. In addition, NC exhibited a synergistic effect with doxorubicin on growth inhibition of the human breast cancer cell lines MCF-7 and MDA-MB-231 [26]. Furthermore, the results showed that NC can inhibit the growth and motility of NSCLC cells, induce apoptosis and arrest cell cycle [27]. Withaferin A is a steroidal lactone with antitumor activity attributable to cell cycle arrest by downregulation of cyclin B1, cyclin A, cyclin-dependent kinase 2 (Cdk2) and p-Cdc2 expression and increase in the levels of phosphorylated checkpoint kinase 1 and 2 (p-Chk1 and p-Chk2), among others. However, There are some limitations associated with Withaferin A, including potential toxicity and poor oral bioavailability [28]. PK1100 is a thiol-modifying compound previously characterized as a p53 reactivator, and a potent inhibitor of Selenoprotein thioredoxin reductase 1 (TXNRD1). In H1299, a non-small cell lung cancer line, PK11007 disrupted the cellular redox balance, leading to impaired autophagy flux and cell death [29]. The curaxin CBL0137 was designed to regulate p53 and NF-κB simultaneously and to prevent the resistance caused by a single target. Functionally, CBL0137 exhibits an antitumor activity in multiple cancers, including glioblastoma, renal cell carcinoma, melanoma, neuroblastoma, and SCLC [30]. CBL0137 has been reported to target cancer stem cells (CSCs) and enhance chemotherapy/monotherapy efficacy. The combination of cisplatin and CBL0137 killed patient-derived and murine SCLC cell lines synergistically [31].

In a published study, most SCLC cell lines were sensitive to TAK-243 monotherapy (EC_50_ median 15.8 nmol/L). TAK-243 sensitivity was associated with genes involving the cell cycle and DNA damage repair [32]. These associations were also observed in SCLC PDXs. TAK-243 synergized with cisplatin/etoposide and olaparib *in vitro* across sensitive and resistant SCLC cell lines. Bigelovin reduced the viability of human colon cancer cells with an IC_50_-value of 5 μM [33]. Exposure to Bigelovin resulted in suppression of NF-κB, degradation of inhibitor of IKK-β and decreases of IκB-α and p65 phosphorylation. Sulforaphene (SFE) significantly inhibited the expression of NF-κB and Follistatin-like protein 1 (FSTL1) [34]. FSTL1 exerted pro-inflammatory and catabolic effects on cultured chondrocytes [35]. Although not statistically significant, SFE improved overall survival in pancreatic cancer patients. The results on prostate-specific antigen (PSA) were inconsistent in prostate cancer. The studies reported no increased adverse events [36]. Eriocalyxin B is a natural ent-kaurane diterpenoid that decreases the phosphorylation of phosphoproteins leading to the inhibition of Akt/mTOR/70 kDa ribosomal protein S6 kinase (p70S6K) signaling pathway. Furthermore, the blockage of autophagy sensitized cells to EriB-induced cell death [37].

CLEFMA exploits the biochemical differences of cancer and normal cells and selectively induces reactive oxygen species (ROS) in malignant cells [38]. CLEFMA may be safely administered to patients because its effective dose as antitumor agent (0.4 mg/kg) is 75 times lower than its maximal tolerated dose (MTD) according to murine data [38]. Bay 11-7082, a specific NF-κB inhibitor, was used at 10 μM as a positive control. Because lung cancer development is associated with constitutive activation of the NF-κB pathway [39] and CLEFMA has previously been reported to inhibit NF-κB and the expression of its target genes, we included Bay 11-7082 to benchmark NF-κB pathway inhibition [40]. CLEFMA treatment of A549 lung cancer cells inhibited the nuclear localization of phospho-p65 subunit of NF-κB. The curcuminoids may potentiate cisplatin’s effect against A549 migration, but may counteract cisplatin’s effect to increase ROS production [41]. Parthenolide (PN) was shown to inhibit NF-κB signaling and other pro-survival signaling pathways, to induce apoptosis and to reduce a subpopulation of cancer stem-like cells in several cancers [42]. Parthenolide is a sesquiterpene lactone that can antagonize paclitaxel-mediated NF-κB nuclear translocation and activation through selectively targeting IKK activity [43]. Parthenolide dramatically lowered the effective dose of Paclitaxel needed to induce cytotoxicity of a wide range of NSCLC cell lines via modulation of the NF-κB/IKK signal cascade. DMAPT was developed to improve oral bioavailability, advanced into Phase I clinical trials, and also shows cytotoxicity comparable to the parent compound within this study [44].

Finally, tumor progression involves the transcription factor NF-κB, a master regulator of inflammation and stress responses, linking intrinsic oncogenic signaling to inflammation and remodeling of tumor microenvironment [7]. During tumorigenesis, NF-κB promotes genomic instability and proliferation through ROS, nitrogen intermediates and anti-apoptotic proteins. Uncontrolled cell proliferation is effected through the transcriptional regulation of cyclines and c-Myc [45,46]. NF-κB intersects with oncogenic signaling pathways such as the PI3K-AKT-mTOR pathway, where cytokine- or growth factor-induced activation of AKT triggers IKKα-dependent NF-κB activation [47]. Additionally, NF-κB sustains proliferative signals by acting downstream of proto-oncogenes such as Ras and c-Myc [48,49]. A variety of NF-κB antagonists with potential clinical applications suppress IKKβ activity [50]. Since NF-κB has a confirmed role in cancer initiation and progression, the use of NF-κB inhibitors for the treatment of various cancers has been well documented. Several studies have shown that dietary components such as polyphenols, terpenes, alkaloids and phenolics from natural sources have anti-proliferation, pro-apoptotic, anti-angiogenic as well as anti-metastatic actions via NF-κB [51]. Among natural products and medicinal plants, triptolide, derived from *Tripterygium wilfordii* (a Chinese herb), has been shown to suppress NF-κB activation in lung cancer cells [19].

NF-κB is a promising anti-cancer target since it plays a role in the progression of cancer and chemoresistance through the activation of a multiplicity of mediators [52]. Intrinsically or constitutively activated NFκB may be critical in the development of drug resistance in solid tumors [53]. NF-κB signaling may protect tumor cells because cytotoxic chemotherapeutics, such as cisplatin, paclitaxel, or doxorubicin, trigger the activation of NF-κB that upregulates anti-apoptotic proteins (like Bcl-2 and Bcl-X_L) and multi-drug resistance transporters, promoting cancer cells survival. Inhibitors like BAY 11-7085 irreversibly block the phosphorylation of IκBα resulting in shutdown of this survival mechanism. Co-treatment with NF-κB inhibitors may lead to a decrease in the expression of survival proteins maximizing caspase-mediated apoptosis. The form of chemotherapy used may determine whether NFκB has a pro- or antiapoptotic effects [54]. For example, in case of ovarian cancer cell lines, inhibition of NFκB activity either by treatment with the IκBα phosphorylation inhibitor BAY 11-7085 or the SN-50 NFκB nuclear translocation inhibitor decreased IκBα phosphorylation and NFκB activity in cisplatin-sensitive A2780 cells and cisplatin-resistant Caov-3 cells and increased apoptosis [53]. Additionally, BAY 11-7085 increased the cisplatin-induced inhibition of the tumor dissemination and synergized with cisplatin in in vitro and in vivo ovarian cancer models. The curcumin derivative CLEFMA possesses superior bioavailability and solubility to the parent compound those of curcumin and exerts antiproliferative effects on cancer cells [55,56]. CLEFMA inhibits tumor growth and metastasis partially by blocking NF-κB-regulated inflammatory and anti-metastatic signaling. Furthermore, CLEFMA was demonstrated to induce cell death in lung adenocarcinoma cells. CLEFMA affects cervical cancer cells by activation of extrinsic and intrinsic apoptotic pathways, possibly through the phosphorylation of ERK, JNK, or p38. In the lung cancer cell line, A549, the combination of cisplatin and the curcuminoids induced cell death through Apoptosis-inducing factor (AIF) and caspase-12 [57].

Parthenolide has been shown to inhibit NF-κB signaling and pro-survival signaling pathways, to induce apoptosis and reduce the number of cancer stem-like cells in several cancers. Several studies have documented that drugs with diverse targets synergize with parthenolide to eliminate cancer cells [58]. For example, Docetaxel in combination with parthenolide decreased tumor growth more efficiently than the single drugs [59]. Parthenolide appreciable lowered Dox-induced NF-κB activity and reduced expression of matrix metalloproteinase-9 (MMP9) [60]. Parthenolide also synergized with Dox against malignant glioblastoma cell lines [61]. Furthermore, it significantly enhanced the efficacy of oxaliplatin against lung cancer cells [58]. Parthenolide synergistically increased the toxicity of cisplatin in glioblastoma rat and human cell lines, overcoming cisplatin resistance [61]. Likewise, parthenolode could also reverse cisplatin resistance of human gastric carcinoma cells [62]. Parthenolide impaired the cell growth in three gastric cancer cell lines and its synergicistic effect was confirmed in combination with paclitaxel and cisplatin [63]. Furthermore, cisplatin acted synergistically in vitro and in vivo with the parthenolide-based compound ACT001 (dimethylamino-micheliolide) [64]. In good correspondence with the available literature, the three NFκB inhibitors exhibited synergistic effects with cisplatin, a finding reported for the first time for these unique circulating tumor cells.

## Conclusion

Results of our compound screening show that several NF-κB-directed drugs exhibit high activity against both SCLC CTC cell lines. These cell lines are unique blood-derived lines that are known to be involved in the dissemination of the tumor and the cause of secondary lesions. SCLC is distinguished by extreme counts of CTCs reaching up to thousands of CTCs/7.5 ml blood whereas for example NSCLC presents with a few CTCs/7.5 ml blood and breast cancer has a poorer prognosis upon the presence of < 5 tumor cells/7.5 ml [65]. Unfortunately, in most cases SCLC is already disseminated at first presentation, arising from small tumors even as the earliest blood vessels are being recruited [66]. Since a range of NF-κB-targeting agents exhibit high cytotoxic activity against these SCLC CTC lines, they may be used to eliminate CTCs. Since CTCs are freely accessible within the circulation, low concentrations of NF-κB-directed inhibitors may suffice to eliminate the tumor cells, in contrast to solid tumors that provide more efficient barriers to the cytotoxic activity of the compounds. Another approach is the reported synergy of cytotoxic drugs with several of the NF-κB-directed inhibitors that could be used to increase the efficacy of the chemotherapy for SCLC. In conclusion, the present results corroborate the important role of NF-κB in SCLC.

## Acknowledgement

None.

## Author contributions

The authors confirm contribution to the paper as follows:

Gerhard Hamilton: Conceptualization, Methodology, Investigation, Writing-original draft, Writing-review & editing, Supervision, Validation, Project administration; Sandra Rath: Investigation, Data curation, Formal analysis, Visualization, Writing-original draft, Writing-review & editing; Marie-Therese Eggerstorfer: Investigation, Data curation, Formal analysis, Visualization, Writing-review & editing. LW: Investigation, Data curation, Writing-review & editing; Maximilian Hochmair: Resources, Data curation, Writing-review & editing; Lukas Weigl: Resources, Data curation, Writing-review & editing.

## Availability of data and materials

Data is available upon reasonable request from the corresponding author.

## Ethics Approval

The cell lines used in this study were acquired with the patients informed consent and according to the guidelines of the Ethics Approval 366/2003 granted by the Ethics Committee of the Medical University of Vienna, Vienna, Austria. The study was conducted according to the Declaration of Helsinki (as revised in 2013).

---

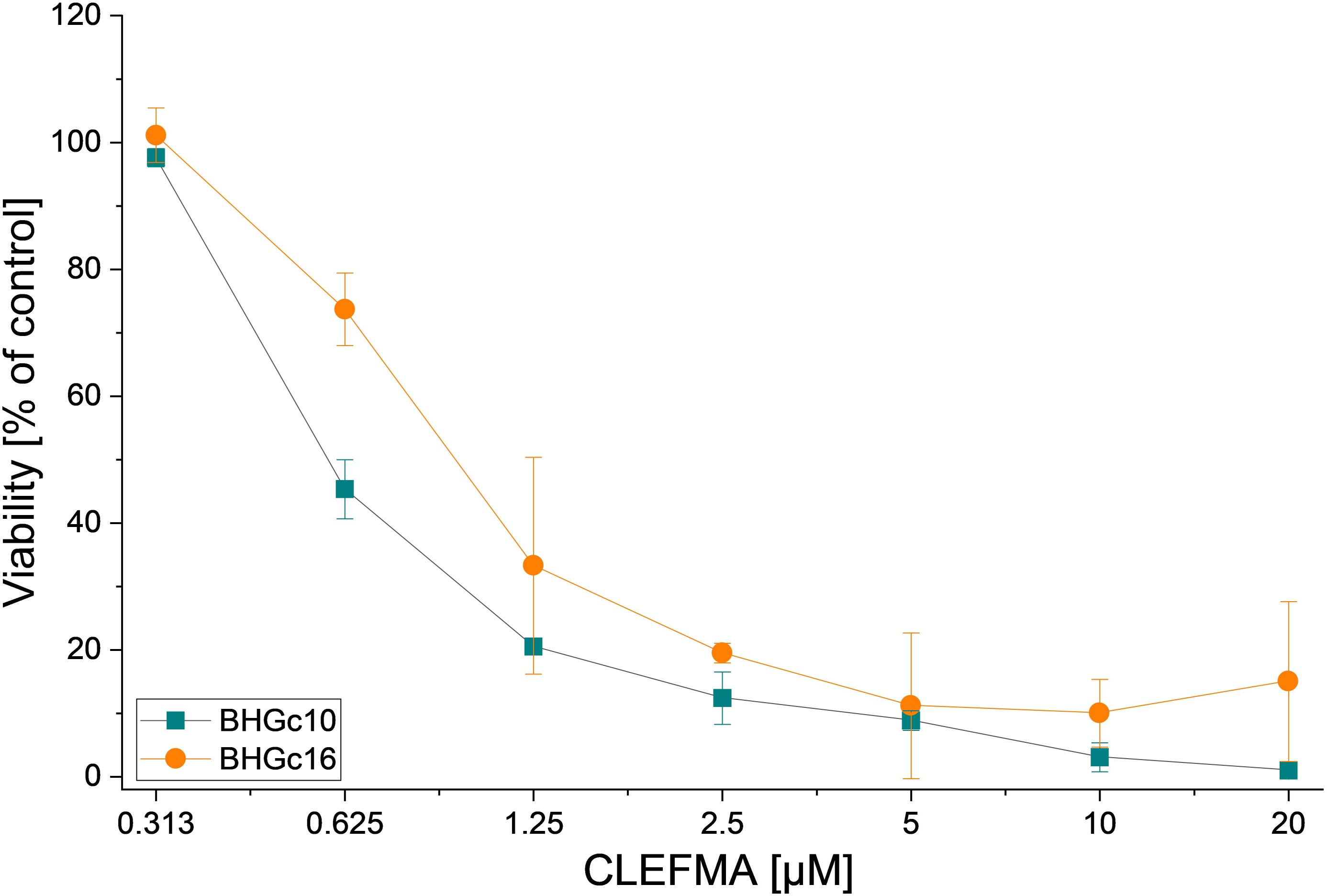

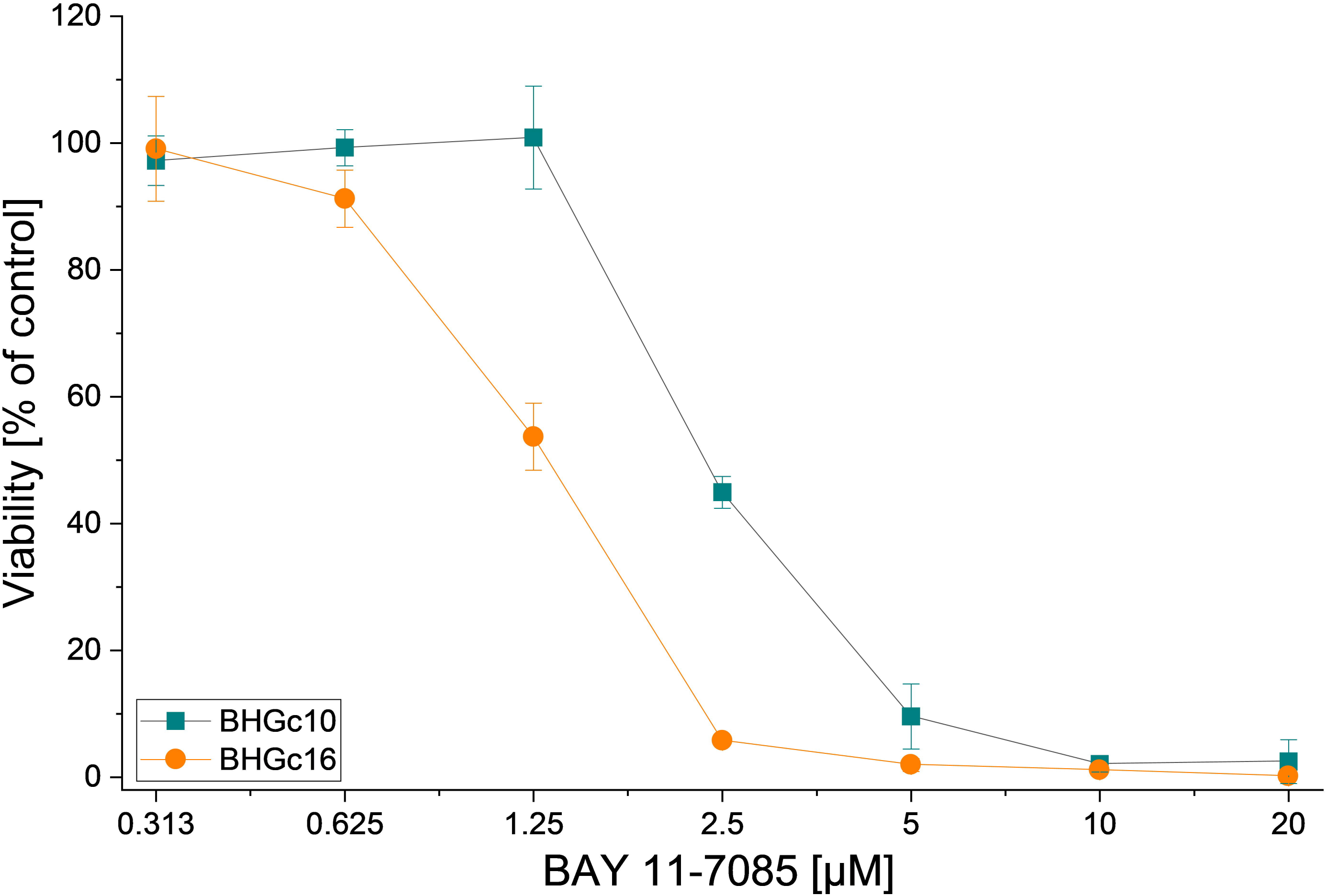

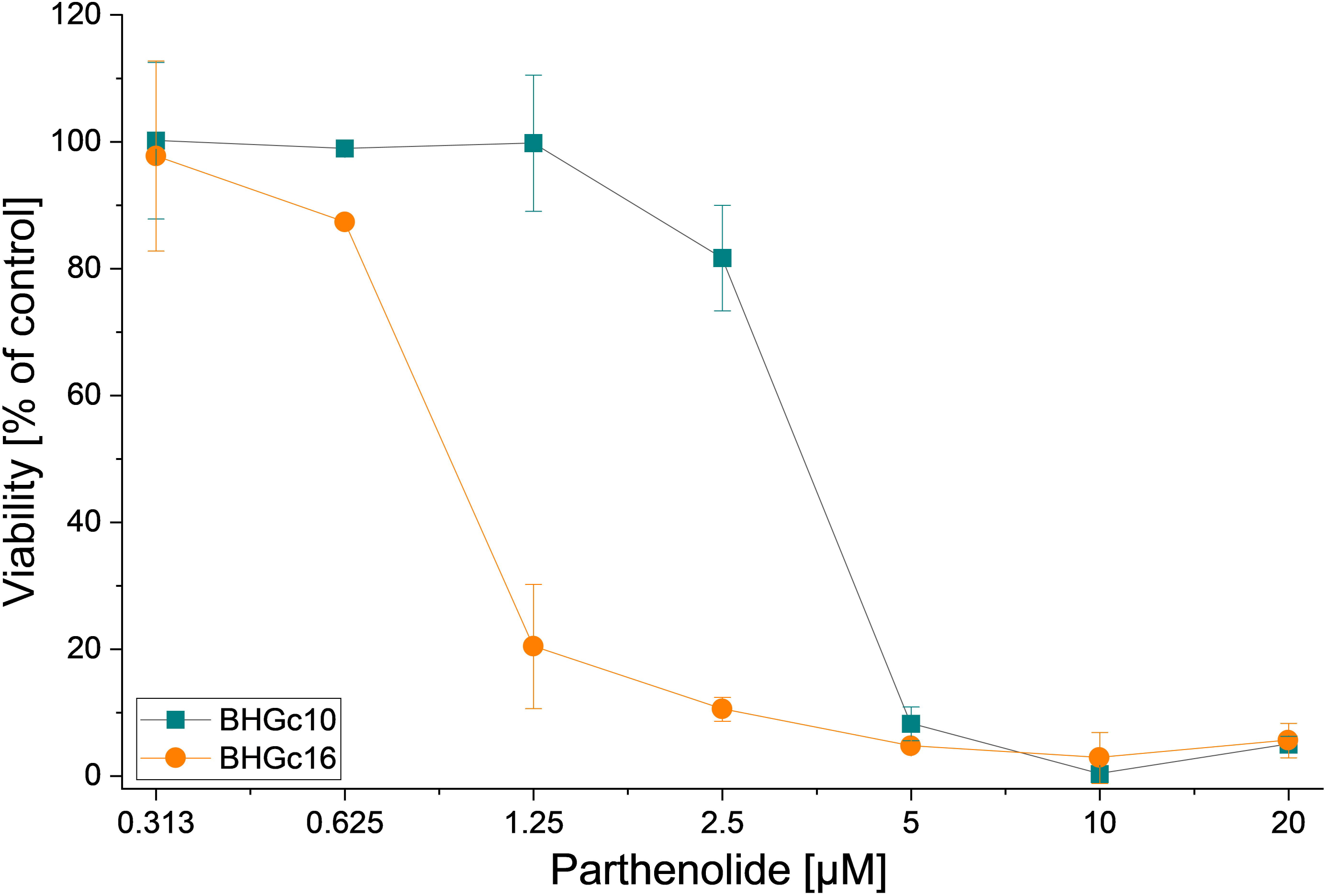

